# AI-agent-assisted discovery of first-in-class covalent inhibitors of Menin with GPU-accelerated SCARdock

**DOI:** 10.64898/2026.12.11.772815

**Authors:** Yuanbao Ai, Xuemei Huang, Haixiao Li, Zhiying Wang, Sen Liu

**Author notes:** These authors contributed equally (Yuanbao Ai, Xuemei Huang).

## Abstract

Menin-MLL protein-protein interaction (PPI) inhibitors are clinical-stage therapies for KMT2A-rearrangement and NPM1-mutant leukemia, yet covalent inhibitors targeting Menin to date engage Cys329 at the mouth of the MLL-binding pocket and exceeds 500 Da, limiting their developability. W develope SCARdock 2.0, a GPU-accelerated covalent-docking platform with a natural-language AI-agent interface and use it to discover new Menin-MLL covalent inhibitors. Dual Cys329- and Cys241-directed screens of two commercial libraries, validated by fluorescence polarization (FP), yielded three ligands: LHX-2 and LHX-12 engage Cys241 covalently, whereas LHX-1 binds non-covalently. Covalent adduct formation was established by Cys241-dependent, Cys329-independent mass shifts. Because the 12-mer MLL_4-15_ FP format reports stabilization rather than displacement by these compounds, inhibition was confirmed with a longer MLL_MBM1-LBM_ construct, which showed time- and concentration-dependent blockade of the Menin-MLL interaction, strongest for LHX-12. LHX-2 and LHX-12 were more cytotoxic in the MYC-high cell line MDA-MB-231 than in the MYC-low cell line T47D. This work identifies Cys241 as a covalently targetable site on Menin, delivers the first Cys241-directed Menin-MLL covalent inhibitors, documents a false-negative mode of the short-peptide FP assay for Menin-MLL inhibitors, and provides the first PPI discovery case for SCARdock. SCARdock 2.0 is freely available at https://github.com/SenLiu-Lab/SCARdock-v2.

## Introduction

The Menin protein encoded by the *MEN1* (Multiple Endocrine Neoplasia type 1) gene located on human chromosome 11q13 is a highly conserved nuclear protein widely expressed in various tissues and cell types throughout the body. Composed of approximately 610 amino acids, the protein adopts a distinctive ‘bent left-hand’ three-dimensional conformation. The ‘palm’ region at its center forms a deep, highly conserved hydrophobic binding pocket that serves as the core structural basis for the protein’s molecular function [1, 2]. This pocket is instrumental in binding a variety of transcription factors [2–4], epigenetic modification enzymes [5], DNA damage repair proteins [6], and signaling pathway regulators [7, 8]. This binding process results in the assembly of multi-protein complexes, playing a pivotal role in numerous biological processes including transcriptional regulation, chromatin modification, maintenance of genomic stability and signal transduction [1, 9]. Furthermore, it has been demonstrated that Menin forms a physiological complex with the mixed-lineage leukemia protein (MLL/KMT2A), which participates in the regulation of the expression of key hematopoietic genes, such as the *HOX* gene cluster. This makes Menin crucial for the differentiation and maintenance of hematopoietic stem cells.

Chromosomal translocations, also known as *MLL* gene rearrangements (*MLL-r*), occur when a gene, such as the MLL gene, changes its chromosomal location. This results in the formation of new fusion proteins known as MLL fusion proteins (MLL-FPs). These proteins contain a distinctive Menin-binding motif (MBM) in their N-terminal region. The MBM binds to Menin with high affinity. However, the C-terminal SET domain of MLL-FPs is replaced by various fusion partners, including AF4, AF9 and ENL [10]. After MLL-FPs are anchored to chromatin via Menin, DOT1L and the super elongation complex (SEC) are continuously recruited to key target gene sites, including *HOXA9* and *MEIS1*. This results in the abnormal accumulation of H3K79me2/3 and the sustained elongation of RNA polymerase II transcription [11, 12], thereby driving the continuous activation of the HOXA9/MEIS1 oncogenic transcriptional program [13, 14]. Sustained upregulation of this program has been identified as pivotal in differentiation arrest, enhanced self-renewal and chemoresistance in leukemic cells.

Recent research has led to the development of small-molecule inhibitors that competitively occupy the hydrophobic binding pocket of Menin, thereby preventing its binding to MLL-FPs [15]. Non-covalent Menin inhibitors, such as revumenib (SNDX-5613) and ziftomenib (KO-539), have demonstrated clear anti-leukemia efficacy in preclinical and clinical studies [16–20]. In the pivotal AUGMENT-101 Phase I/II trial, revumenib achieved an overall response rate (ORR) of 63.2% and a complete remission (CR/CRh) rate of approximately 30% in patients with relapsed or refractory MLL-rearranged acute myeloid leukemia (AML) [16, 17]. This led to its approval by the FDA, marking the formal entry of Menin-targeted therapy into clinical practice. Ziftomenib has also demonstrated promising response rates in MLL-rearrangement and NPM1-mutant AML and significant synergistic effects when combined with the BCL-2 inhibitor venetoclax [21, 22]. Several other non-covalent inhibitors are also in clinical development, including Enzomenib (DSP-5336) [23], DS-1594a [24, 25] and Bleximenib (JNJ-75276617) [20, 26]. However, as clinical trials progress, the issue of acquired resistance has become increasingly apparent. Research has shown that point mutations in key amino acid residues of the Menin binding pocket (e.g. M327I, G331R and T349M) directly impair the binding of non-covalent inhibitors [27, 28]. The M327I mutation in particular has been shown to induce cross-resistance to multiple inhibitors, including revumenib, posing a significant challenge to long-term disease control [29].

Covalent drugs have become a major therapeutic modality in the last decade, largely due to the ideological shift on their efficiency, toxicity, and ability to target undruggable proteins [30]. To facilitate the discovery of covalent drugs, many in silico tools have been developed since 2014 [31–39]; however, very few (CovDock-LO/CovDock-VS, DOCKTITE, SCARdock, DOCKovalent) were validated by thorough experimental data, especially by discovering new covalent drugs [40–43]. Among these in silico covalent drug discovery tools, the SCARdock protocol presented by our lab has been the only one validated experimentally on both electrophilic (pyruvoyl) and nucleophilic (Cys and Ser) protein residues thus far [39, 43–45]. Moreover, SCARdock’s successes were achieved on both mono-proteins and a protein complex [43–45]. Furthermore, integrated with warhead activity calculation, SCARdock achieved an over 70% successful hit ratio [43]. Nonetheless, the potential of SCARdock to discover first-in-class covalent inhibitors and protein-protein-interaction blockers has not been validated.

Covalent inhibitors form stable chemical bonds with the target protein, either reversibly or irreversibly. This offers the potential for more sustained target occupation and helps to overcome some of the resistance caused by low-affinity mutations [46]. All existing Menin covalent inhibitors target the Cys329 residue within the binding pocket. The irreversible covalent inhibitor BMF-219, which has entered clinical trials, has preliminarily demonstrated anti-tumour activity in MLL-rearrangement acute myeloid leukemia (AML), chronic lymphocytic leukemia (CLL) and diffuse large B-cell lymphoma [47, 48]. Preclinical studies have shown M-525 and M-808 to effectively inhibit *HOXA9* and *MEIS1* expression at low nanomolar concentrations [49, 50]. M-1121 builds on this by enhancing affinity through the introduction of a rigid linker, addressing the low oral bioavailability of M-525 and M-808 [51].

In this work, we enhanced our previous SCARdock protocol by developing a GPU-accelerated version of SCARdock (SCARdock 2.0). To facilitate AI-agent applications, we further incorporated an AI-agent-driven functionality. With this improved SCARdock, we identified first-in-class covalent inhibitors targeting Cys241 (instead of the previously used Cys329) of Menin and demonstrated their anti-cancer potency.

## Results

### 1. Cys329-targeted screening with SCARdock 2.0

Previously, we presented SCARdock as a workflow for screening covalent drugs through non-covalent docking [52, 53]. Encouraged by its successful application on various targets [43–45], we now developed it into an integrated software (SCARdock 2.0) (Fig. 1A). SCARdock 2.0 has a simplified screening procedure and takes two inputs, a PDB file and a ligand library (SMILES, SDF, or docking-ready PDBQT formats). After a user provides the covalent residue in the target protein, SCARdock 2.0 runs all steps automatically, including protein preparation, pocket definition, ligand preparation, docking, filtering, and candidate output. Optionally, the user can configure filtering rules or provide a reference ligand for candidate filtering. To facilitate the use of SCARdock by general researchers, AI-agent functionality was also implemented in SCARdock 2.0. With this functionality, a user can use natural language and chats to screen covalent drugs (Fig. 1B). Moreover, the docking step of the previous SCARdock protocol was based on CPU-based AutoDock Vina 1.1.2 [54], which was quite slow when screening large ligand libraries. SCARdock 2.0 implemented AutoDock Vina 1.2 [55], by default, which showed a 2-fold speed increase (Fig. 1C). Furthermore, two GPU-based modules based on PocketVina and AutoDock-GPU were integrated [56, 57], which significantly accelerated the docking process further.

**Figure 1.**
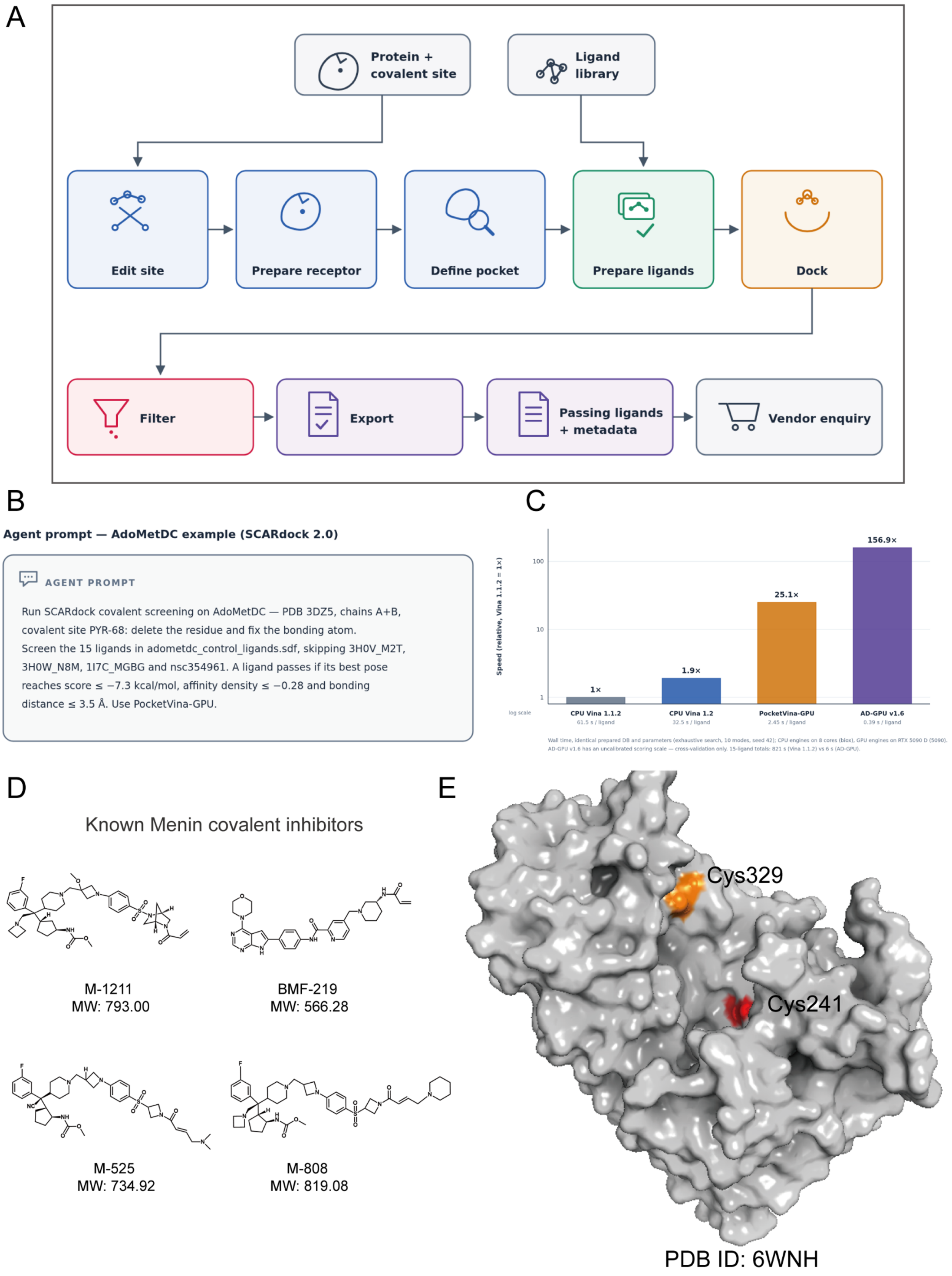
Discovery of Menin covalent inhibitors with SCARdock 2.0. **(A**) Schematic of the SCARdock 2.0 integrated workflow: protein and ligand preparation, pocket definition, covalent docking, filtering, and candidate output. (**B**) AI-agent interface: a user submits a natural-language query and SCARdock 2.0 executes the full screening pipeline. (**C**) Docking speed comparison between CPU-based AutoDock Vina 1.1.2 and GPU-accelerated modules (PocketVina, AutoDock-GPU). (**D**) Known covalent Menin inhibitors (all targeting Cys329) and their molecular weights (>500 Da). (**E**) Menin structure (PDB: 6WNH) highlighting Cys329 at the entrance of the MLL-binding pocket (top) and Cys241 at the pocket bottom (bottom), illustrating the geometric rationale for Cys241 as a more favorable covalent target for small molecules.

We performed virtual screening of Menin covalent inhibitors using the AI-agent-assisted SCARdock 2.0. According to previous covalent drug discovery practice targeting Menin, we first tried to screen new covalent inhibitors targeting Cys329. Considering druggability, we screened for compounds with molecular weights less than 500 Da and identified nine candidates (Supplementary Table S1). However, a competition-based fluorescence polarization (FP) assay using a fluorescein-labelled MLL_4-15_ peptide failed to detect any inhibition by these nine compounds (Supplementary Fig. S1). Upon reviewing the known Menin covalent inhibitors targeting Cys329, we realized that they have large molecular weights (> 500 Da) (Fig. 1D). A likely reason is that Cys329 is located at the entrance of the MLL-binding pocket, resulting in an unfavorable binding site (Fig. 1E). Therefore, covalent inhibitors targeting Cys329 must be large enough to extend to the bottom of the MLL-binding pocket for better binding support. In fact, Cys329 is not essential for Menin’s PPIs, although it is accessible to properly positioned electrophilic warheads and serves as a strategic anchoring point. Nonetheless, we noticed that there is another exposed cysteine residue (Cys241) is located at the bottom of the MLL-binding pocket (Fig. 1E), although it has not been explored for Menin covalent inhibitor discovery. We reasoned that Cys241 might be a better target of Menin covalent inhibitors and chose to target it by screening candidate ligands with SCARdock 2.0.

### 2. Screening of new covalent ligands targeting Menin Cys241

Based on the screening result targeting Cys241, we purchased 11 compounds (named LHX-1 to LHX-11) for experimental validation after expert evaluation of the docking conformation and scaffold diversity (Supplementary Table S2). The compounds were experimentally screened with the FP assay (Supplementary Fig. S2). No significant inhibition (polarization decrease) was observed for any compounds; however, LHX-1 and LHX-2 exhibited concentration-dependent reversed signals (polarization increase) (Supplementary Fig. S2). Conversely, the unlabeled MLL_4-15_ peptide showed decreased polarization signals, consistent with its competition with the FITC-labeled MLL_4-15_ peptide. Considering that the competing peptide used in the FP assay was small and the MLL-binding pocket is large (Fig. 2B), we hypothesized that these two compounds could be stabilizing instead of competing with FITC-MLL_4-15_ (Fig. 2C). Thus, we reconfirmed using FP assay that LHX-1 and LHX-2 exhibited concentration-dependent reversed signals (increased polarization), which was not caused by the compounds themselves (Fig. 2D). Then, we performed the FP assay under varying incubation time of the compound and Menin at varied compound concentrations. The inhibition signals of the unlabeled MLL_4-15_ peptide were not time-dependent, and the signal increase of LHX-1 was also time-independent (Fig. 2E). However, the signal increase of LHX-2 was time-dependent (Fig. 2E). In the Menin C241G mutant, the polarization increase of LHX-1 remained unchanged, but the polarization increase of LHX-2 disappeared (Fig. 2E). The time-independent and Cys241-independent binding of LHX-1 indicates that this compound did not engage Menin through covalent attachment to Cys241. Conversely, the binding of LHX-2 was both time-dependent and Cys241-dependent, indicating that LHX-2 covalently bound to Cys241. Encouraged by these findings, we re-examined the data of the Cys329-targeted compounds and noticed that MCULE-767440918 (named as LHX-12) also exhibited increased polarization signal (Supplementary Fig. S1). We re-tested this compound and confirmed that the observed polarization increase of LHX-12 was also time-dependent (Fig. 2F) and Cys241-dependent (Fig. 2F). These data indicate that LHX-12 also stabilized the binding of unlabeled MLL_4-15_ peptide in the FP assay, and it bound with Menin by covalently attaching to Cys241. Note that although LHX-12 was a candidate targeting Cys329, it was also shown up in the Cys241-targeted screen. However, its bonding-atom distance (Fig. 2A) exceeded the 4.0 Å distance cutoff, indicating possible local flexibility around Cys241 of Menin.

**Figure 2.**
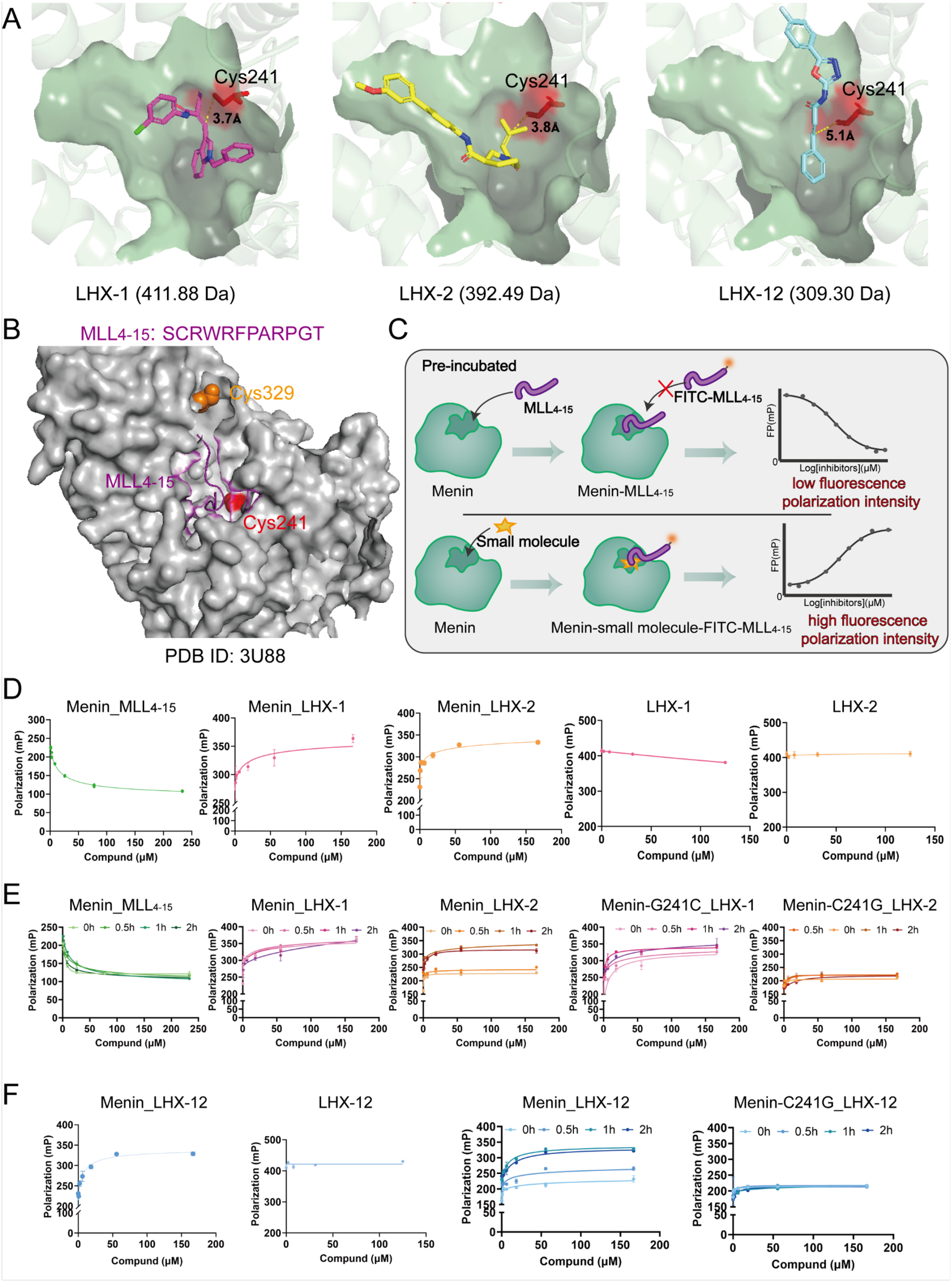
Identification of Cys241-targeting covalent Menin inhibitors by FP assay. **(A**) Docking conformations of LHX-1, LHX-2, and LHX-12 in the Menin Cys241 pocket. (**B**) Menin-MLL complex structure (PDB ID: 3U88) highlighting the position of MLL_4-15_ (shown in purple) within Menin’s MLL-binding pocket. (**C**) Schematic illustrating why a covalent compound at Cys241 could increase (rather than decrease) the polarization signal: the compound stabilizes or reorganizes the Menin-peptide complex instead of displacing FITC-labeled MLL_4-15_. (**D**) FP assays measuring the binding of LHX-1 and LHX-2 to the Menin protein, as well as intrinsic fluorescence polarization of the compounds themselves, showed that an increase in polarization occurs when the compounds bind to Menin. The MLL_4-15_ peptide is included as a competitor control. (**E**) Time-dependent FP assay (0, 0.5, 1, 2 h) with wild-type Menin and C241G mutant. LHX-2 showed a time-dependent polarization increase, whereas LHX-1 did not. (**F**) FP assay data measuring the binding of LHX-12 with Menin, the intrinsic fluorescence polarization of LHX-12, and time-dependent (0, 0.5, 1, 2 h) binding of LHZ-12 with wild-type Menin and C241G mutant.

Collectively, by investigating an unexpected artifact of the MLL_4-15_-based inhibitor screening assay, we identified three new Menin-binding ligands, among which LHX-1 is a non-covalent ligand and the other two are covalent ligands. LHX-2 and LHX-12 are the first covalent Menin ligands targeting its Cys241. The identification of LHX-12 revealed that Menin likely has high local flexibility around Cys241 and supported our hypothesis that Cys241 can be a better option for discovering covalent Menin inhibitors with smaller molecular weights.

### 3. New inhibitors block Menin-MLL interaction

Because the short-peptide FP assay cannot distinguish true inhibition from stabilization of the Menin-peptide complex, we sought to confirm whether LHX-1, LHX-2, and LHX-12 directly inhibit Menin-MLL binding. We used GST-MLL_MBM1-LBM_, a fusion protein retaining the MLL N-terminal MBM1 (Menin binding motifs 1, MLL_4-15_) and the adjacent leucine-binding motif (LBM) [2], to provide a substantially larger interaction surface than the 12-mer peptide. To evaluate whether these compounds inhibit the Menin-MLL_MBM1-LBM_ interaction, we performed a GST pull-down assay (Fig. 3A). Menin was pre-incubated with each compound for 0, 1, or 3 h at molar ratios of 20:1 or 50:1 (compound: protein), followed by incubation with GST-MLL_MBM1-LBM_. The His-SUMO-Menin band was visualized by SDS-PAGE (Fig. 3B). GST alone was used as a negative control, and the MLL_4-15_ peptide served as a positive control for inhibition. A darker His-SUMO-Menin band indicated weaker inhibitory activity. No His-SUMO-Menin band was detected in the GST-only lane, confirming that GST does not interact with His-SUMO-Menin (Fig. 3B).

**Figure 3.**
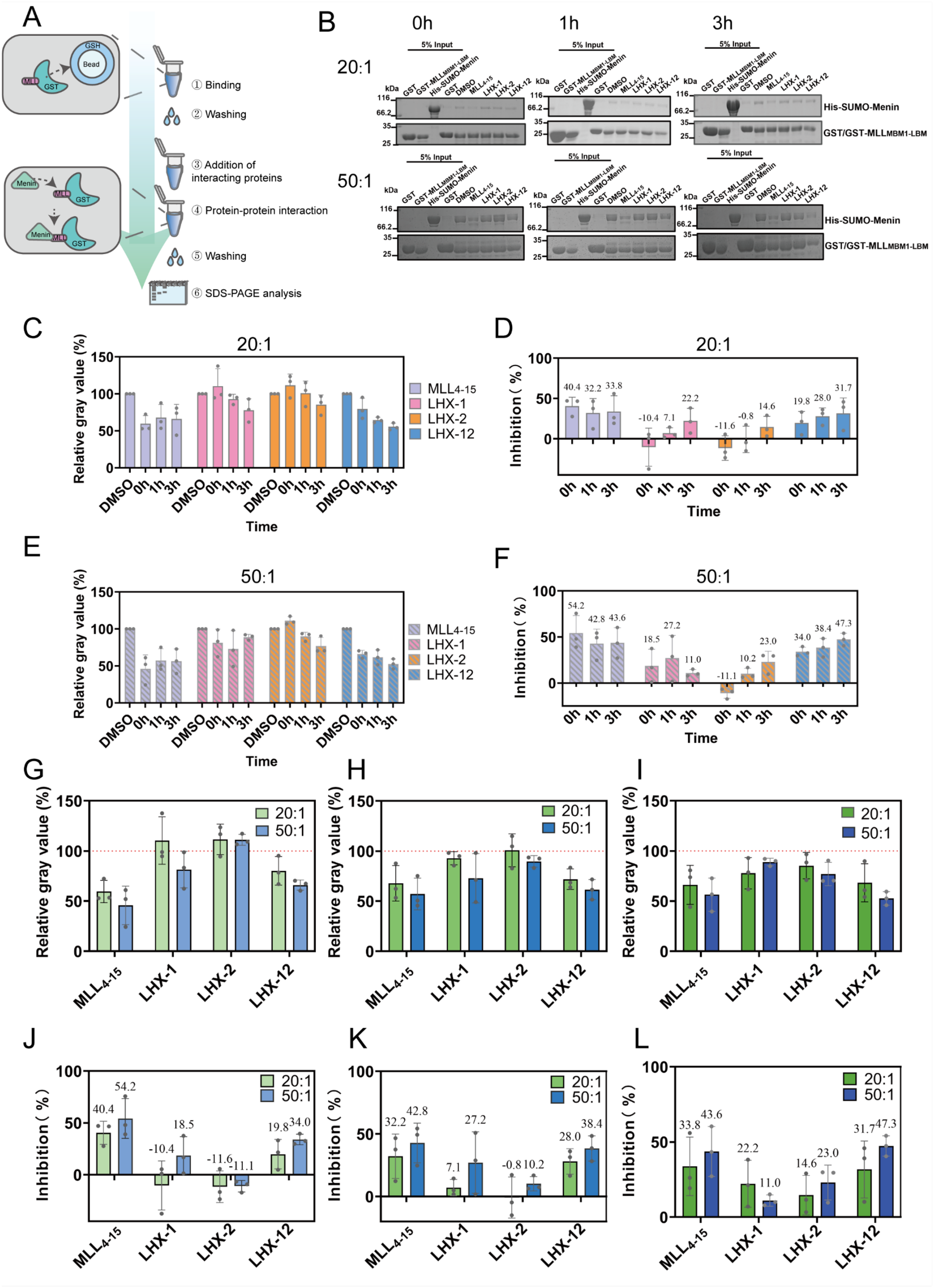
New covalent inhibitors block Menin-MLL interaction. **(A**) Schematic of the GST pull-down assay: His-SUMO-Menin is pre-incubated with the test compound, then mixed with GST-MLL_MBM1-LBM_. Bound Menin is eluted and resolved by SDS-PAGE. (**B**) Representative SDS-PAGE gel showing His-SUMO-Menin bands after pull-down with GST-MLL_MBM1-LBM_ at compound: protein ratios of 20:1 and 50:1 and incubation times of 0, 1, and 3 h. GST alone (no MLL) is the negative control and MLL_4–15_ peptide is the positive control. (**C-F**) Densitometric quantification (C, E) and corresponding bar graphs of the inhibition rate (D, F) at 20:1 (C-D) and 50:1 (E-F) molar ratios across the three incubation times. (**G-L**) Densitometric quantification and bar graphs of inhibition rate at 20:1 (G-J) and 50:1 (K-L) across the three incubation times, showing concentration–response relationships. Data are presented as mean ± SD (n = 3).

Densitometric quantification (Fig. 3C, 3E) showed that the MLL_4-15_ peptide and LHX-12 exhibited strong inhibition at both 20:1 and 50:1 molar ratios (Fig. 3D, 3F), whereas the inhibition rates of LHX-1 and LHX-2 were markedly lower. Consistent with a covalent mechanism, LHX-12 showed enhanced inhibition with longer incubation at both ratios (Fig. 3D, 3F), and LHX-2 displayed a similar but weaker time-dependent trend. In contrast, LHX-1 did not show increased inhibition upon extending the incubation time to 3 h at the 50:1 ratio (Fig. 3F). Concentration-response analysis across all three incubation time points revealed that MLL_4-15_, LHX-2, and LHX-12 all exhibited clear concentration-dependent inhibition (Fig. 3G-3L). LHX-1 was the only compound whose apparent inhibitory activity decreased with increasing concentration after 3 h of incubation (Fig. 3L).

In summary, the GST pull-down assay with the longer MLL_MBM1-LBM_ construct confirmed that all three compounds inhibit the Menin-MLL interaction, with LHX-12 being the most potent. The time-dependent enhancement of LHX-12 and LHX-2 inhibition is consistent with their covalent binding to Cys241 inferred above. This assay also overcomes the limitation of the short-peptide FP assay, which could not resolve whether the compounds acted as true inhibitors or as stabilizers of the Menin-peptide complex.

### 4. New covalent inhibitors bind to Menin Cys241

To confirm that Menin is the direct protein target of these inhibitors, we performed the thermal-shift assay (TSA) and the solvent-induced protein precipitation (SIP) assay. In the TSA, His-SUMO-Menin was incubated with each compound at a 20:1 molar ratio and subjected to a temperature gradient. Band intensities on SDS-PAGE were quantified to determine the melting temperature (Tm) (Fig. S3A–3C). Compared with the DMSO control, LHX-1, LHX-2, and LHX-12 each increased the Tm of Menin by approximately 2 °C (Fig. S3D), indicating enhanced thermal stability upon compound binding. In the SIP assay, the resistance of Menin to organic-solvent-induced precipitation was measured (Fig. S3E–3F). The ΔC₅₀ values for LHX-1, LHX-2, and LHX-12 all exceeded 2% relative to the DMSO control (Fig. S3G, 3H), confirming that these compounds increase the conformational stability of Menin. Together, these data identify Menin as the binding target of all three inhibitors.

To verify covalent adduct formation, we measured the molecular weight of pre-incubated Menin by MALDI-TOF mass spectrometry. After 1 h incubation at a 20:1 molar ratio, a mass increase consistent with covalent binding was observed for LHX-2 and LHX-12, but not for LHX-1 (Fig. 4A–C), in agreement with the non-covalent nature of LHX-1 established in Section 2. To confirm that covalent bond formation occurs at Cys241 rather than Cys329, we prepared Menin C241G and C329A mutants. Incubation with the C241G mutant revealed no mass increase for LHX-2 or LHX-12 (Fig. 4D–4F), confirming that Cys241 is required for covalent engagement. In contrast, the C329A mutant still showed a mass increase for both compounds (Fig. 4G–4I), demonstrating that their binding is independent of Cys329.

**Figure 4.**
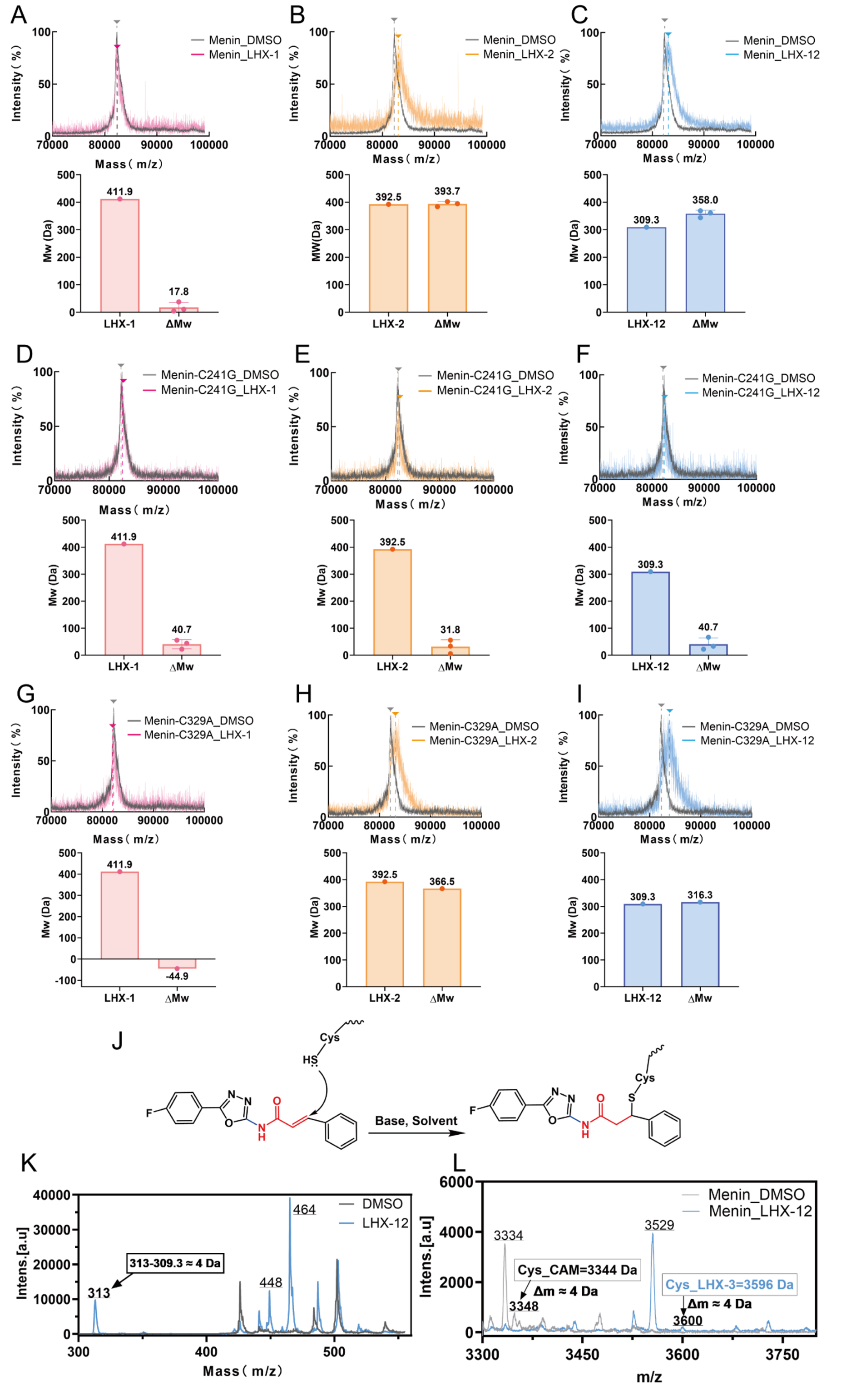
New covalent inhibitors bind to Menin Cys241. **(A-C**) MALDI-TOF MS spectra of wild-type Menin after 1 h incubation with LHX-1 (A), LHX-2 (B), or LHX-12 (C) at a 20:1 molar ratio, with mass shifts relative to the DMSO control indicated. (**D-F**) MALDI-TOF MS spectra of Menin C241G mutant incubated with LHX-1 (D), LHX-2 (E), or LHX-12 (F); no mass increase is observed for LHX-2 or LHX-12. (**G-I**) MALDI-TOF MS spectra of Menin C329A mutant incubated with LHX-1 (G), LHX-2 (H), or LHX-12 (I); mass increases for LHX-2 and LHX-12 persist, confirming Cys329 independence. (**J**) Schematic of the Michael addition reaction between the electrophilic warhead of LHX-12 and the Cys241 thiol (–SH). (**K**) MALDI-TOF MS spectrum of free LHX-12 (measured mass 313 Da; theoretical 309.3 Da). (**L**) MALDI-TOF MS spectrum of the tryptic digest of Menin containing the Cys241-spanning peptide (MEVAFMVCAINPSIDLHTDSLELLQLQQK). Gray, IAM-modified control (m/z 3348); light blue, LHX-12-Menin adduct (m/z 3600), consistent with covalent attachment of LHX-12 (313 Da) at Cys241.

To map the modification site at the peptide level, we performed tryptic peptide mass spectrometry. Menin was incubated with LHX-2 or LHX-12 at 25 °C for 30 min at a 50:1 molar ratio, followed by urea denaturation and iodoacetamide (IAM) alkylation of unmodified cysteines. According to the ExPASy PeptideMass prediction, trypsin digestion of Menin yields a peptide spanning the Cys241 site with the sequence MEVAFMVCAINPSIDLHTDSLELLQLQQK (theoretical mass, 3286.65 Da). Because covalent attachment via Michael addition adds the small-molecule mass without loss of atoms, the mass of the modified peptide is expected to equal the sum of the peptide mass and the ligand mass (Fig. 4J). The LHX-12-Menin adduct peptide was detected at m/z 3600, close to the theoretical m/z of 3596 Da (peptide + LHX-12) (Fig. 4L). The IAM-modified control peptide was detected at m/z 3348 versus a theoretical 3343.7 Da, showing a similar +4 Da deviation. MALDI-TOF analysis of free LHX-12 yielded a measured m/z of 313 Da versus a theoretical 309.3 Da (Fig. 4K). The small m/z offsets could be due to unassigned matrix/adduct effects. These data directly demonstrate that LHX-12 forms a covalent bond with the Cys241 residue of Menin.

Taken together, these results confirm that LHX-2 and LHX-12 form covalent bonds with Cys241 of Menin, establishing Cys241 as a covalently targetable site and identifying two first-in-class Cys241-targeting Menin covalent inhibitors.

### 5. Cellular activity of the new Menin inhibitors

In addition to MLL-rearranged leukemia, Menin has been implicated in breast cancer cell development and therapy [58, 59]. Menin enhances MYC expression and transcriptional activity to promote cancer progression [8]. Emerging evidence indicates that Menin silencing suppresses proliferation in ER-positive breast cancer cells and disrupts MYC signaling [60]. We therefore compared the antiproliferative effects of Menin inhibitors in breast cancer cells with differential MYC expression levels. We tested our Menin inhibitors on two breast cancer cell lines, the triple-negative breast cancer cell line MDA-MB-231 and the luminal A T47D cell line, which exhibits distinct differences in MYC expression (Fig. 5A). We first assessed the effects of MI-503 (positive control; non-covalent Menin inhibitor), LHX-1, LHX-2, and LHX-12 on cell viability at 24, 48, and 72 h. In MDA-MB-231 cells, MI-503 and LHX-2 significantly reduced viability in a time-dependent manner, whereas LHX-1 showed no significant cytotoxicity (Fig. 5B). In T47D cells, LHX-2 and LHX-12 induced moderate growth inhibition, while LHX-1 did not reduce viability (Fig. 5C). Dose–response curves further confirmed that MI-503 and LHX-2 exerted concentration- and time-dependent cytotoxicity in MDA-MB-231 cells (Fig. 5D, 5E). LHX-1 showed negligible activity in both cell lines even at the highest tested concentrations. The other inhibitors, including the non-covalent inhibitor MI-503 and our newly identified covalent inhibitors LHX-2 and LHX-12, displayed higher cytotoxicity on MDA-MB-231 cells than on T47D cells. These data suggest that breast cancer cells with high MYC expression levels are more sensitive to Menin inhibitors than breast cancer cells with low MYC expression levels.

**Figure 5.**
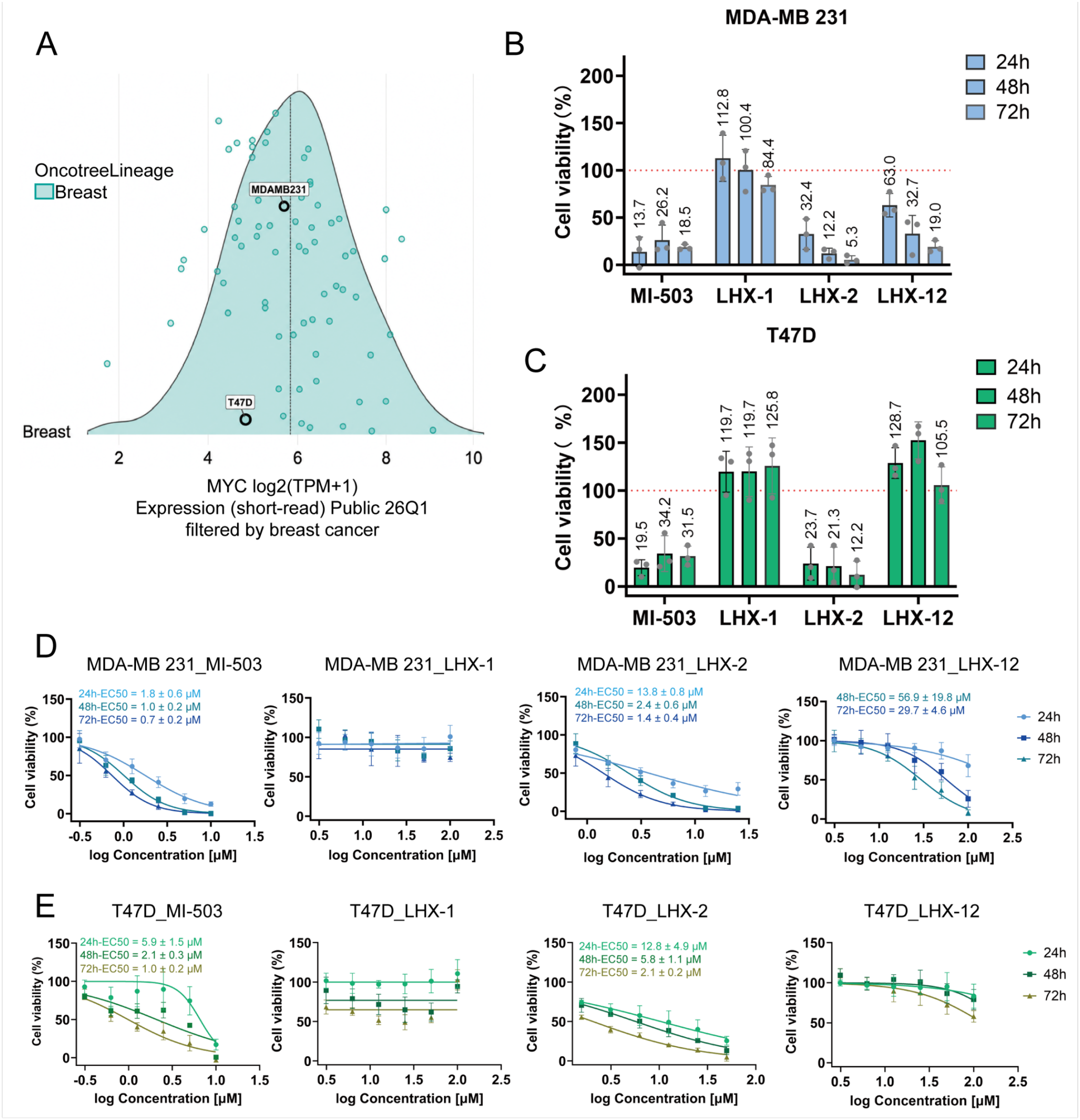
Cytotoxic effects of LHX-1, LHX-2, and LHX-12 in breast cancer cell lines. (**A**) MYC expression levels across breast cancer cell lines in the DepMap portal [63]; MDA-MB-231 (high MYC) and T47D (low MYC) are highlighted. (**B-C**) Cell viability of MDA-MB-231 (B) and T47D (C) cells after 24, 48, and 72 h treatment with MI-503 (positive control; Menin non-covalent inhibitor), LHX-1, LHX-2, or LHX-12, assessed by CCK-8 assay. (**D-E**) Dose-response curves and EC₅₀ fitting for MDA-MB-231 (D) and T47D (E) cells at 24, 48, and 72 h. The EC_50_ values for different time points were fitted from the curves, with some not determined.

## Discussion

Menin assembles transcriptional regulatory complexes with various transcription factors, playing essential roles in chromatin remodeling and gene transcription. In MLL-rearranged (MLL-r) leukemia, the Menin-MLL complex persistently activates downstream HOX gene clusters, driving uncontrolled proliferation of hematopoietic cells. Disrupting the Menin-MLL interaction is therefore a promising therapeutic strategy for MLL-r leukemia and, as emerging evidence suggests, for other cancers in which Menin-dependent transcription is aberrant.

Covalent inhibitors form stable covalent adducts with their target and often confer long-lasting inhibitory effects. All existing Menin covalent inhibitors BMF-219, M-525, M-808, and M-1121 react with Cys329 within the Menin binding pocket [55–61]. However, their relatively high molecular weights (>500 Da) compromise druggability. In this study, we identified Cys241, located at the bottom of the MLL-binding pocket, as a previously unexplored covalent target on Menin. Using our newly developed SCARdock 2.0, we discovered LHX-2 and LHX-12 as the first Cys241-targeting covalent inhibitors of Menin, with molecular weights well below 350 Da. This establishes a new structural and chemical paradigm for Menin covalent inhibition and provides a basis for next-generation inhibitors with improved druggability.

A notable methodological finding is that the conventional short-peptide FP assay was insufficient for screening Menin PPI inhibitors. Because the MLL_4–15_ peptide is small relative to the spacious Menin pocket, covalent compounds binding at Cys241 can stabilize rather than compete with the peptide, producing an increase rather than a decrease in polarization. This caveat had not been recognized in previous Menin inhibitor screens [61, 62]. By switching to a longer MLL_MBM1-LBM_ construct in the GST pull-down assay, we successfully detected the inhibitory activity of LHX-2 and LHX-12, providing a more reliable readout for Menin PPI inhibitors. This finding has practical implications for the design of future Menin inhibitor screening campaigns.

The identification of LHX-2 and LHX-12 also represents the first PPI inhibitor discovery case for SCARdock, extending its validated scope beyond mono-protein targets to a large PPI interface. This is significant because PPI surfaces are generally considered more challenging for drug discovery. The success of SCARdock in this context, combined with the GPU-accelerated SCARdock 2.0 framework and AI-agent interface, broadens the applicability of the protocol to a wider range of therapeutic targets.

We also note that LHX-1, identified in the Cys241-targeting screen, was ultimately confirmed as a non-covalent Menin binder rather than a covalent inhibitor. LHX-1 retained non-covalent binding, indicating that the failure was at the bond-forming step rather than at non-covalent recognition. According to the two-step binding hypothesis of covalent inhibitors, a reasonable explanation is that either the covalent warhead of LHX-1 is not active enough or the bonding atom of the warhead is not positioned well to form the covalent bond. This case highlights a boundary of the current protocol and suggests that improving non-covalent docking and incorporating warhead reactivity prediction could improve successful hit-to-lead ratio.

LHX-12 presents a distinct and instructive scenario. It was originally identified as a Cys329-targeting candidate, and its Cys241 bonding-atom distance exceeded our 4.0 Å filtering threshold in Cys241-targeted docking. Therefore, although LHX-12 was not a top Cys241-targeting candidate, it was experimentally confirmed as a Cys241 covalent inhibitor. This outcome suggests that the current scoring function and rigid-receptor assumption may underestimate the binding affinity of compounds that engage Cys241 through favorable local flexibility of the Menin side chain. Incorporating induced-fit or ensemble-based sampling, along with distance-relaxed filtering rules for flexible binding regions, could improve the hit identification rate of SCARdock in future iterations. In contrast, LHX-2 was a direct Cys241-targeting candidate identified within the standard filtering criteria and was validated as a bona fide covalent inhibitor, providing a direct validation of SCARdock’s predictive power for Cys241-targeting hit discovery.

In summary, this study identifies and validates Cys241 as a new covalent target on Menin, delivers the first Cys241-targeting covalent Menin inhibitors (LHX-2 and LHX-12), and establishes the first PPI inhibitor discovery case for the SCARdock protocol. The GPU-accelerated SCARdock 2.0 with AI-agent functionality provides an accessible, high-throughput platform for covalent drug discovery. Together, these advances offer a proof-of-concept framework for the rational design of next-generation, low-molecular-weight Menin covalent inhibitors that target an alternative cysteine site, potentially overcoming the druggability limitations of existing Cys329-directed inhibitors.

## Materials and Methods

### Virtual screening of Menin covalent inhibitors

The structure used for screening was 6WNH (PDB ID). The MCE_L0094V virtual screening compound library (MedChemExpress) and the Mcule In Stock compound library (MCULE) were used as the ligand sources. After warhead filtering, 52,470 and 106,952 compounds were available for docking from these two libraries, respectively. SCARdock 2.0 developed based on our previous SCARdock protocol was used for virtual screening [43, 44, 54]. The full code and instruction of SCARdock 2.0 can be obtained at https://github.com/SenLiu-Lab/SCARdock-v2. The reference filtering rules were: score, −8.0 kcal/mol; affinity density, −0.27; bonding-atom distance, 4.0 Å. After visual examination, candidate compounds were purchased from the commercial vendors for experimental validation. The compounds were at least 90% pure as validated by the vendors.

### Expression and Purification of the His-SUMO-Menin Protein

*E. coli* BL21 competent cells were transformed with pET28a-6×His-SUMO-Menin. A single colony was used for small-scale culture and glycerol-stock preparation. Cells from the glycerol stock were grown in LB medium containing 50 μg/mL kanamycin at 37 °C and 200 rpm to an OD_600_ of 0.6–0.8. Expression was induced with 0.5 mM IPTG at 16 °C and 200 rpm for 16 h. Cells were harvested, resuspended in ice-cold lysis buffer (50 mM HEPES, pH 8.0; 50 mM NaH_2_PO_4_; 300 mM NaCl; 5 mM imidazole), and sonicated on ice. After centrifugation at 12,000 rpm for 40 min at 4 °C, the supernatant was applied to a Ni-NTA gravity-flow affinity column. The column was washed with buffer containing 50 mM HEPES (pH 8.0), 50 mM NaH2PO4, 300 mM NaCl, and 20 mM imidazole, and His-SUMO-Menin was eluted with buffer containing 250 mM imidazole (pH 8.0). The eluate was concentrated and exchanged into low-salt buffer (20 mM HEPES, pH 8.0; 100 mM NaCl) before strong anion-exchange chromatography. Buffer A was the low-salt buffer and buffer B contained 1 M NaCl. A linear gradient of buffer B (1%/mL) was applied, with the UV signal monitored continuously. When the UV absorbance increased markedly, the gradient was held at a constant buffer B concentration to elute the corresponding peak. Peak fractions were collected separately and concentrated. Samples (approximately 5 μg protein) were mixed with loading buffer containing 5% (v/v) β-mercaptoethanol, heated at 95 °C for 10 min, and analyzed by 12% SDS-PAGE. The fraction with the highest purity was further purified by size-exclusion chromatography in 20 mM HEPES (pH 8.0), 150 mM NaCl, and 1 mM TCEP-HCl. The purified protein was concentrated and stored at - 80 °C.

### Expression and Purification of GST-MLL_MBM1-LBM_

*E. coli* BL21 competent cells were transformed with pGEX6P-1-GST-MLL_MBM1-LBM_. Cells from a glycerol stock were grown in LB medium containing 100 μg/mL ampicillin at 37 °C and 200 rpm to an OD_600_ of 0.6–0.8. Expression was induced with 0.1 mM IPTG at 16 °C and 200 rpm for 16 h. Cells were harvested, resuspended in ice-cold lysis buffer (50 mM HEPES, pH 8.0; 150 mM NaCl; 1 mM DTT; 0.01% (v/v) Tween-20), and sonicated on ice. After centrifugation at 12,000 rpm for 40 min at 4 °C, the supernatant was applied to a GST affinity column. The column was washed with lysis buffer, and GST-MLL_MBM1-LBM_ was eluted with lysis buffer supplemented with 20 mM GSH. The eluate was then analyzed by 12% SDS-PAGE. The eluate was concentrated, exchanged into storage buffer (20 mM HEPES, pH 8.0; 150 mM NaCl; 1 mM TCEP-HCl), concentrated again, and stored at −80 °C.

### Fluorescence polarization assay

The unlabeled MLL_4-15_ containing the MBM1 region was used as a competitive positive control. Each assay was performed in a total volume of 330 μL containing 1.9 μM Menin, 6.3 nM FITC-labeled MLL_4-15_, and 5% (v/v) DMSO in reaction buffer (50 mM HEPES, pH 7.5; 50 mM NaCl; 1 mM DTT and 0.1 mg/mL BSA). Positive controls (PCs) contained unlabeled MLL_4-15_ at final concentrations of 0, 1, 2.9, 8.6, 25.9, 77.7, or 233.3 μM, whereas compound groups contained serially diluted test compounds. Menin was preincubated with unlabeled MLL_4-15_ or test compounds at 25 °C for 1 h before the addition of FITC-labeled MLL_4-15_. Samples were transferred to black 96-well plates (100 μL per well, three replicates). Fluorescence polarization was measured with excitation at 480 nm and emission at 528 nm. Concentration and response data were fitted using the [Inhibitor] vs. response - Variable slope (four parameters) model in GraphPad Prism 10.

For preincubation time-course experiments, PC and compound groups were prepared as described above, and Menin was preincubated with unlabeled MLL_4-15_, or test compounds at 25 °C for 0, 0.5, 1, or 2 h. All other conditions were identical to those of the FP assay.

### Thermal-Shift Assay (TSA)

His-SUMO-Menin was diluted to 5 μM in protein buffer (50 mM HEPES, pH 8.0; 150 mM NaCl; 1 mM TCEP-HCl) and incubated with test compounds at a compound-to-protein molar ratio of 20:1 for 1 h at 25 °C. Controls received an equal volume of DMSO. Each sample was aliquoted into 10 PCR tubes (10 μL per tube) and heated for 3 min at 35, 38, 41, 44, 47, 50, 53, 56, 59, or 62 °C. After cooling to room temperature, samples were centrifuged at 12,000 rpm for 15 min at 4 °C, and 8 μL of each supernatant was analyzed by 12% SDS-PAGE. Band intensities in destained gels were quantified using ImageJ and normalized to the 35 °C sample (100%). T_m_ values were obtained by nonlinear fitting to the Boltzmann sigmoid equation in GraphPad Prism 10, and data are presented as mean ± SD. The change in melting temperature ( Δ T_m_) of each compound was calculated by subtracting the T_m_ value obtained for the protein alone (DMSO control) from the T_m_ value obtained in the presence of the compound.

### Solvent-Induced Protein Precipitation Assay (SIP)

His-SUMO-Menin was diluted to 7.5 μM in protein storage buffer (50 mM HEPES, pH 8.0; 150 mM NaCl; 1 mM TCEP-HCl) and incubated with test compounds at a compound-to-protein molar ratio of 20:1 for 1 h at 25 °C. Controls received an equal volume of DMSO. AEA solution comprised acetone, ethanol, and acetic acid (50:50:0.1, v/v/v). Each incubated sample was aliquoted into nine 200 μL PCR tubes (8 μL per tube), and protein storage buffer and AEA solution were added to a final volume of 12 μL and final AEA concentrations of 0, 2, 4, 6, 8, 10, 12, 14, or 16% (v/v). Samples were agitated at 25 °C for 20 min and centrifuged at 15,000 rpm for 15 min at 4 °C. Supernatants (8 μL) were analyzed by 12% SDS-PAGE. Band intensities in destained gels were quantified using ImageJ and normalized to the sample without AEA (100%). The AEA concentration causing half-maximal precipitation (C_50_) was determined by nonlinear fitting to the Boltzmann sigmoid equation in GraphPad Prism 10, and data are presented as mean ± SD. The ΔC_50_ value of the compound was calculated by subtracting the C_50_ value obtained for the protein alone (DMSO control) from the C_50_ value obtained in the presence of the compound.

### Intact protein MALDI-TOF MS analysis

His-SUMO-Menin (10 μg) was diluted to 10 μL with PBS (pH 8.0) and incubated with test compounds at a compound-to-protein molar ratio of 20:1 for 1 h at 25 °C. Blank controls received an equal volume of DMSO. Sinapinic acid matrix (10 mg/mL) was prepared in TA30 solution [acetonitrile/0.1% aqueous TFA (30:70, v/v)]. An aliquot of the incubated mixture (5 μL) was mixed thoroughly with an equal volume of matrix, and 1.0 μL of the final mixture was spotted onto a MALDI target plate and air-dried. Spectra were acquired on a Bruker autoflex speed MALDI-TOF mass spectrometer in linear positive-ion (LP) mode using flexControl software, analyzed with flexAnalysis, and plotted with GraphPad Prism 10. All spectra of compound-treated samples were compared with those of DMSO-treated controls to determine mass shifts.

### Peptide mass fingerprinting by MALDI-TOF MS

Target peptide masses were calculated using ExPASy PeptideMass. His-SUMO-Menin (20 μg) was diluted to 20 μL with PBS (pH 8.0) in 200 μL PCR tubes and incubated with test compounds at a compound-to-protein molar ratio of 50:1 for 30 min at 25 °C. Controls received an equal volume of DMSO (final concentration ≤ 1%). An equal volume of 8 M urea containing 1 M Tris-HCl (pH 8.0) was added, followed by DTT to a final concentration of 10 mM. Samples were rotated at 37 °C for 1 h, alkylated with 40 mM IAM for 30 min at 25 °C in the dark, and diluted with 100 mM Tris-HCl (pH 8.0) to a urea concentration below 2 M. Proteins were digested overnight at 37 °C with trypsin at a trypsin-to-protein ratio of 1:50 (w/w). Digestion was stopped by adding 10% TFA to pH <3. After centrifugation at 2,000 × g for 5 min, supernatants were desalted using C18 StageTips. The StageTips were conditioned with 30 μL of acetonitrile (ACN) and equilibrated with 30 μL of 0.1% TFA by centrifugation at 3,000 × g for 1 min at each step. Samples were loaded onto the StageTips in 50 μL aliquots and centrifuged at 3,000 × g for 2 min. After washing with 30 μL of 0.1% TFA (3,000 × g, 1 min; repeated twice), Bound peptides were eluted with 10 μL of TA80 solution [acetonitrile/0.1% (v/v) aqueous TFA, 80:20, v/v] by centrifugation at 3,000 × g for 1 min; elution was repeated twice. The eluates were combined, and 5 μL of the combined eluate was mixed with an equal volume of freshly prepared 2,5-dihydroxybenzoic acid matrix (20 mg/mL in TA30 solution). The mixture (1.0 μL) was spotted onto a MALDI target plate and air-dried before MS acquisition.

### GST Pull-Down Assay

GST magnetic beads (Beyotime) were resuspended, aliquoted into eighteen 1.5 mL tubes, and washed three times with 500 μL of PBS (pH 8.0). Beads were incubated with 100 μg of GST or GST-MLL_MBM1-LBM_ in 500 μL of PBS for 2 h at 4 °C with rotation and washed three times with 500 μL of PBS. Six 1.5 mL tubes were each loaded with 300 μg His-SUMO-Menin and mixed with test compounds or MLL_4-15_ peptide at compound/peptide-to-protein molar ratio of 20:1 or 50:1. Blank controls received DMSO at the same volume used for compound treatment [final DMSO concentration ≤ 1% (v/v)]. Mixtures were adjusted to 600 μL with PBS and incubated at 25 °C. At 0, 1, and 3 h, 200 μL of each mixture was added to the beads, adjusted to 500 μL with PBS, and incubated overnight at 4 °C with rotation. Beads were washed three times with PBS, and bound proteins were eluted with ice-cold GSH elution buffer [50 mM HEPES, pH 8.0; 150 mM NaCl; 1 mM DTT; 0.01% (v/v) Tween-20; 20 mM GSH. GST], GST-MLL_MBM1-LBM_, and His-SUMO-Menin (5 μg each) served as input controls. Inputs and eluates (10 μL each) were analyzed by 12% SDS-PAGE. GST, GST-MLL_MBM1-LBM_, and His-SUMO-Menin band intensities in destained gels were quantified using ImageJ. The band-intensity ratios of His-SUMO-Menin to GST-MLL_MBM1-LBM_ were normalized to the corresponding DMSO control (set as 100%). Inhibition (%) was calculated as 100% minus the normalized band-intensity ratio. Data are presented as mean ± SD.

### Cell culture

Human breast cancer cell lines T47D and MDA-MB-231 were obtained from the China Center for Type Culture Collection (CCTCC; Wuhan, China). T47D cells were authenticated by the vendor using short tandem repeat (STR) profiling. Frozen cells were thawed in a 37 °C water bath with gentle shaking for no more than 3 min. After external disinfection of the cryovials, cell suspensions were transferred to 15 mL tubes, and the vials were rinsed twice with complete medium. Cells were centrifuged at 1,500 rpm for 5 min and resuspended in 1 mL of complete medium. T47D cells were maintained in RPMI-1640 medium and MDA-MB-231 cells in L-15 medium, each supplemented with 10% (v/v) FBS and 1% (v/v) penicillin–streptomycin. T47D cells were cultured at 37 °C with 5% CO_2_, whereas MDA-MB-231 cells were cultured at 37 °C without CO_2_. On day 3, the spent medium was discarded, and the cells were gently washed twice with PBS along the flask wall. After PBS was completely removed, 12 mL of fresh complete medium was added, and the cells were returned to the incubator. At approximately 90% confluence, cells were washed with PBS and detached with 2.5 mL of trypsin working solution (fivefold dilution in PBS) for 1–2 min at 37 °C. Digestion was stopped with 3 mL of complete medium. Cells were collected by gentle pipetting, centrifuged at 1,500 rpm for 5 min, and resuspended in 3 mL of complete medium. Viable cells were counted using a hemocytometer after 2 min of trypan blue staining according to the manufacturer’s instructions. T47D and MDA-MB-231 cells were seeded at 1.0 × 10⁶ cells per T75 flask and cultured for approximately 48 h to approximately 90% confluence before subsequent experiments.

### Cell Viability Assay

Cells were cultured to approximately 90% confluence at 37 °C with 5% CO_2_ (T47D) or without CO_2_ (MDA-MB-231) and assayed after two passages. T47D cells were seeded in sterile, enzyme-free 96-well plates at 7 × 10⁴, 5 × 10⁴, or 3 × 10⁴ cells/mL (100 μL per well), and MDA-MB-231 cells at 6 × 10⁴, 5 × 10⁴, or 4 × 10⁴ cells/mL(100 μL per well). After overnight adhesion, medium was removed, and 100 μL of test compound at 100 μM in assay medium [the corresponding medium containing 5% (v/v) FBS and 1% (v/v) penicillin–streptomycin] was added per well. DMSO served as the negative control for both cell lines, and MI-503 as the positive control. Each condition was tested in triplicate. After 24, 48, or 72 h of treatment, the medium was replaced with 100 μL of assay medium containing 5% (v/v) CCK-8, and cells were incubated at 37 °C for 2 h. Absorbance at 450 nm (OD_450_) was measured using a microplate reader, and data are presented as mean ± SEM.

### EC₅₀ Assay

T47D and MDA-MB-231 cells were seeded in sterile, enzyme-free 96-well plates (100 μL per well) at 7 × 10⁴, 5 × 10⁴, and 3 × 10⁴ cells/mL and at 6 × 10⁴, 5 × 10⁴, and 4 × 10⁴ cells/mL, respectively. After overnight adhesion, the medium was removed, and cells were treated with MI-503, LHX-1, LHX-2, or LHX-12. The highest starting concentrations for T47D cells were 10, 100, 50, and 100 μM for MI-503, LHX-1, LHX-2, and LHX-12, respectively; the corresponding concentrations for MDA-MB-231 cells were 10, 100, 25, and 100 μM. For each compound, six concentrations were prepared by twofold serial dilution in assay medium, including the highest concentration, and 100 μL of each dilution was added per well. DMSO at the same final concentration as in the corresponding compound dilutions served as the negative control. Each concentration was tested in triplicate. After 24, 48, or 72 h of treatment, cell viability was measured using the CCK-8 assay. EC_50_ values were calculated in GraphPad Prism 10 using the log(inhibitor) vs. response variable-slope (four-parameter) model, and data are presented as mean ± SEM.

## Author contributions

Conceptualization, S.L.; methodology, S.L.; software, S.L.; validation, S.L., Y.B.A., X.M.H., H.X.L.; formal analysis, S.L., Y.B.A., X.M.H., H.X.L.; investigation, X.M.H., H.X.L., Y.B.A., S.L., Z.Y.W.; resources, S.L.; writing-original draft preparation, Y.B.A., X.M.H.; writing-review and editing, S.L.; visualization, S.L., Y.B.A., X.M.H.; supervision, S.L.; project administration, S.L.; funding acquisition, S.L. All authors have read and agreed to the published version of the manuscript.

## Acknowledgements

We would like to thank the support from the other members of our lab. This research was funded by the National Natural Science Foundation of China grant number [31971150], the Department of Science and Technology of the Hubei Provincial People’s Government grant numbers [2024AFA014, 2019CFA069], and the Open Project Funding of the Key Laboratory of Fermentation Engineering (Ministry of Education) grant number [202609FE11].

## Supplementary Data

Supplementary Data is available online. Supplementary Tables S1 and S2 list the virtual-screening candidates purchased from Mcule and MedChemExpress for the Cys329-targeted and Cys241-targeted campaigns, respectively, together with their vendor identifiers, 2-D structures, and molecular weights. Supplementary Figures S1 and S2 show the primary fluorescence polarization (FP) screening results for the nine Cys329-directed and eleven Cys241-directed candidates (LHX-1 to LHX-11), respectively. Supplementary Figure S3 provides the preliminary validation of Menin as the binding target by gel-based thermal shift assay (A–D) and solvent-induced protein precipitation (E–H); data are presented as mean ± SD, n = 3.

## Data Availability

All data supporting the findings of this study are contained within this article and its Supplementary Data.

## Code Availability

SCARdock 2.0 is freely available for academic use at https://github.com/SenLiu-Lab/SCARdock-v2 under MIT license.

