## Supplemental Figures and Tables for "AI-agent-assisted discovery of first-in-class covalent inhibitors of Menin with GPU-accelerated SCARdock"

[#] These authors contributed equally.

[*]Corresponding author: senliu.ctgu@gmail.com


#### This file includes:

Supplementary Figures S1 to S3

Supplementary Tables S1 to S2

### Supplementary Figures S1 to S8

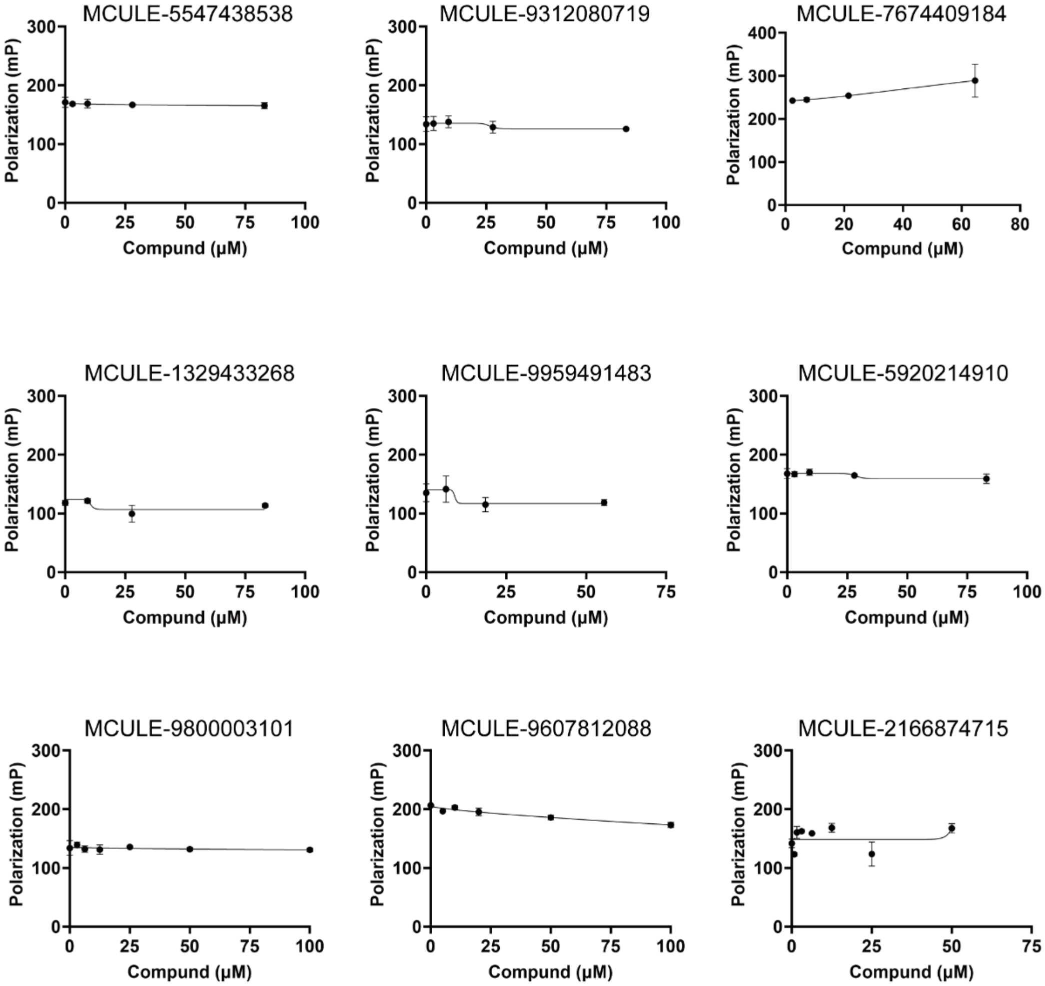


**Figure S1.** Primary FP screening of Cys329-targeting Menin covalent inhibitor candidates. Fluorescence polarization signals for nine Cys329-targeting compounds (Supplementary Table S1) against Menin with FITC-$MLL_{4\text{-}15}$. No compound produced the expected polarization decrease. The polarization increase observed for MCULE-767440918 (later designated LHX-12) is indicated.

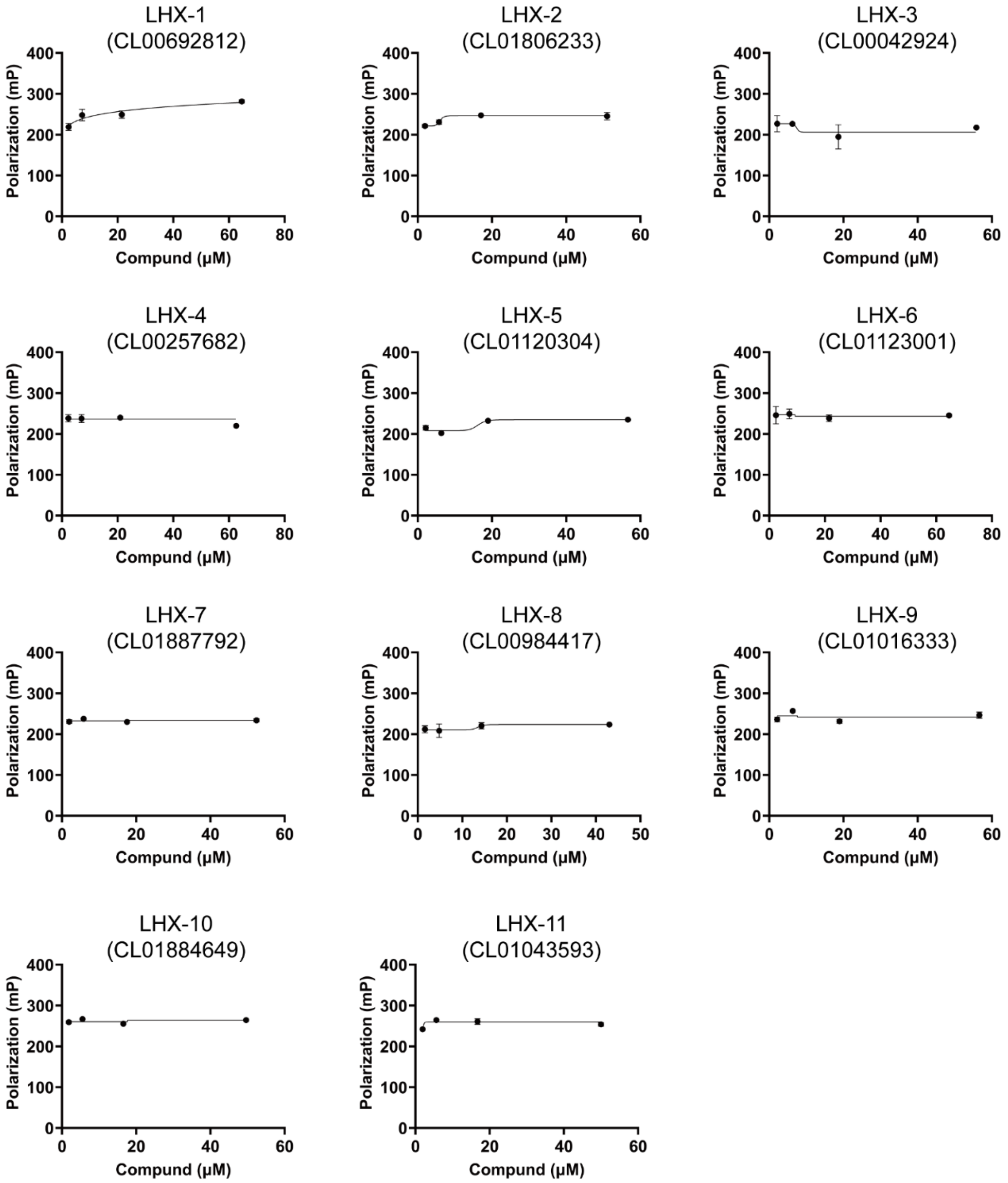


**Figure S2.** Primary FP screening of Cys241-targeting Menin covalent inhibitor candidates. Fluorescence polarization signals for 11 Cys241-targeting compounds (LHX-1 to LHX-11; Supplementary Table S2) against Menin with FITC-$MLL_{4\text{-}15}$. LHX-1 and LHX-2 show concentration-dependent polarization increases. The $MLL_{4\text{-}15}$ peptide control shows the expected polarization decrease.

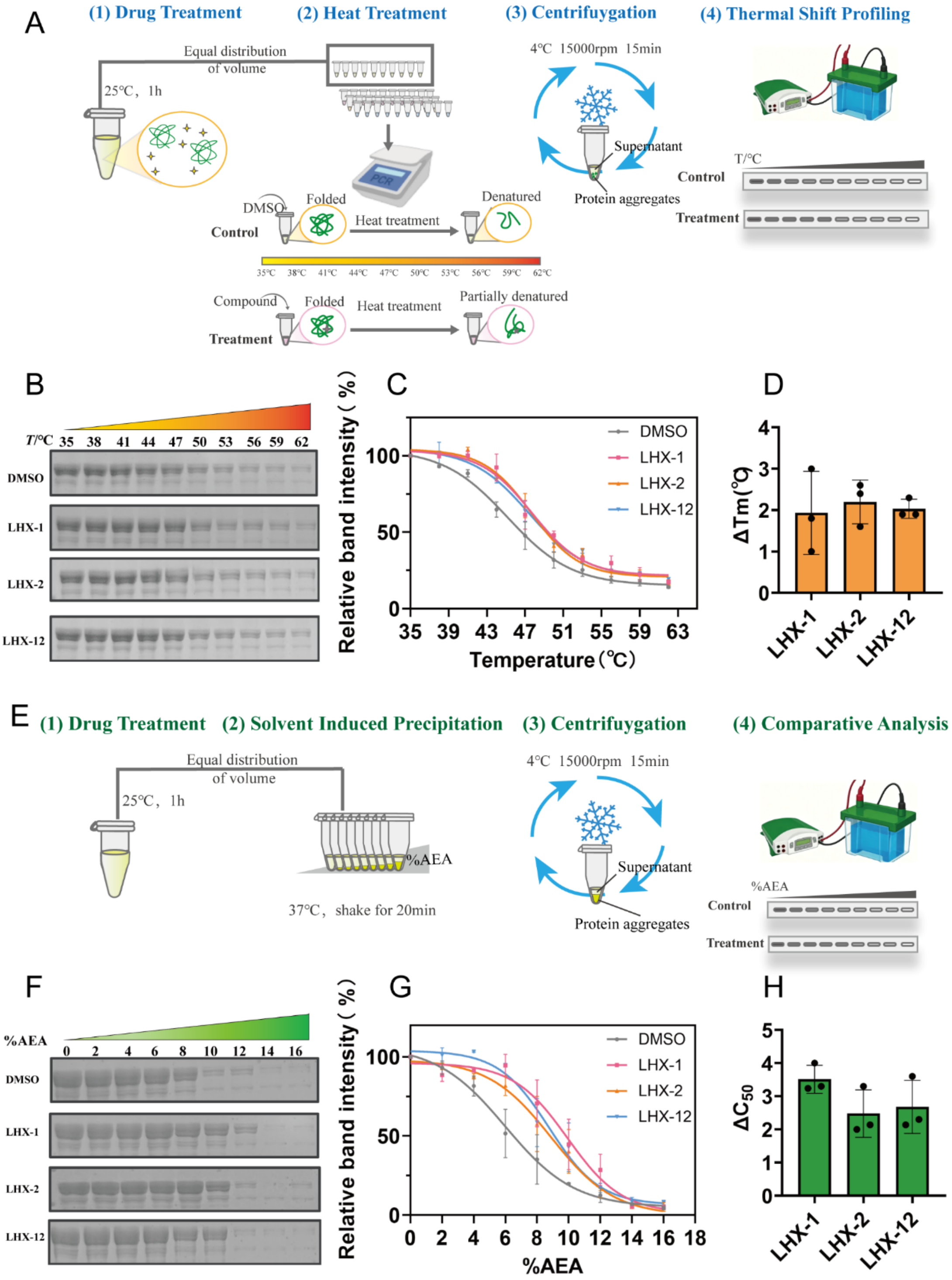



**Figure S3.** TSA and SIP assays confirming Menin as the binding target. **(A**) Schematic of the gel-based thermal-shift assay. (**B**) SDS-PAGE analysis of soluble His-SUMO-Menin after incubation with LHX-1, LHX-2, or LHX-12 and heating at 35-62 °C in 3 °C increments. (**C**) Thermal denaturation curves (Boltzmann sigmoid fit) with band intensity at 35 °C normalized to 100%. (**D**) ΔTm of each compound relative to the DMSO control (mean ± SD, n = 3). (**E**) Schematic of the solvent-induced protein precipitation (SIP) assay. (**F**) SDS-PAGE analysis of Menin after exposure to 0–16% (v/v) AEA (acetone/ethanol/acetic acid, 50:50:0.1). (**G**) Precipitation curves (Boltzmann sigmoid fit) with 0% AEA normalized to 100%. (**H**) $\Delta C_{50}$ of each compound relative to the DMSO control (mean ± SD, n = 3).

### Supplementary Tables S1 to S2

**Supplementary Table S1. The experimentally tested compounds in screening novel Menin Cys329 inhibitors. These compounds purchased from Mcule.**

| MCULE ID | Compounds substructure | Molecular mass |
| --- | --- | --- |
| MCULE-5547438538 | 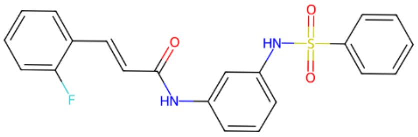 | 396.09 |
| MCULE-9312080719 | 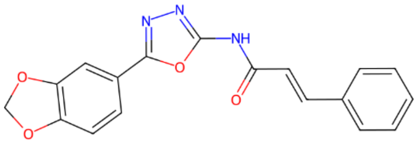 | 335.32 |
| MCULE-7674409184 | 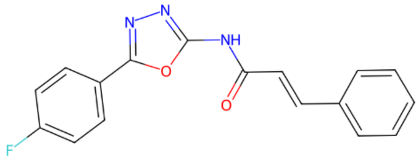 | 309.30 |
| MCULE-1329433268 | 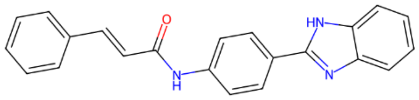 | 339.40 |
| MCULE-9959491483 | 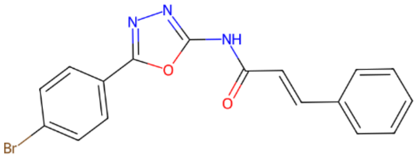 | 370.21 |
| MCULE-5920214910 | 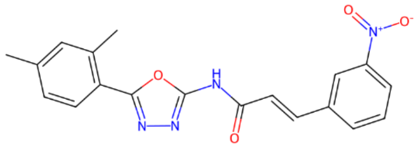 | 364.36 |
| MCULE-9800003101 | 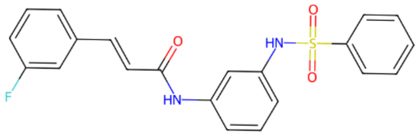 | 396.44 |
| MCULE-9607812088 | 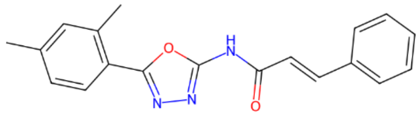 | 319.36 |
| MCULE-2166874715 | 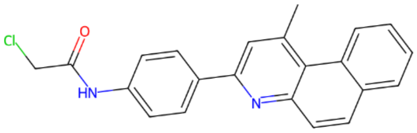 | 360.84 |

**Supplementary Table S2. The experimentally tested compounds in screening novel Menin Cys241 inhibitors. These compounds purchased from MedChemExpress.**

| Compounds name | MCE ID | Compounds substructure | Molecular mass |
| --- | --- | --- | --- |
| LHX-1 | CL00692812 | 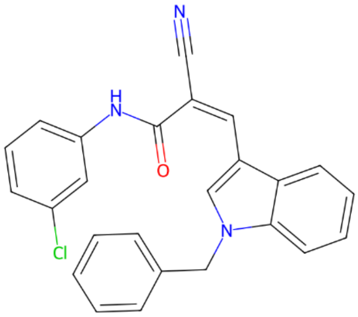 | 411.88 |
| LHX-2 | CL01806233 | 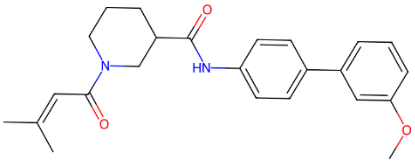 | 392.49 |
| LHX-3 | CL00042924 | 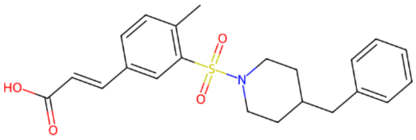 | 399.50 |
| LHX-4 | CL00257682 | 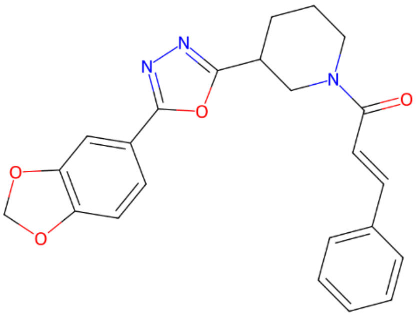 | 403.43 |
| LHX-5 | CL01120304 | 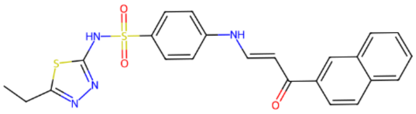 | 464.56 |
| LHX-6 | CL01123001 | 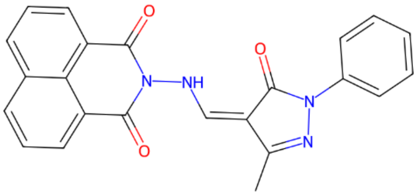 | 369.40 |

| | | | |
|---|---|---|---|
| LHX-7 | CL01887792 | 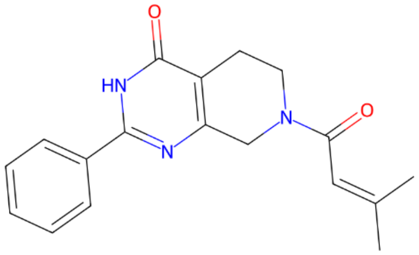 | 309.36 |
| LHX-8 | CL00984417 | 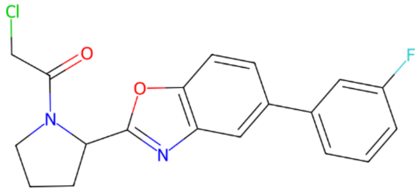 | 358.79 |
| LHX-9 | CL01016333 | 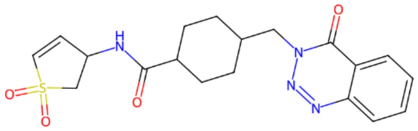 | 402.47 |
| LHX-10 | CL01884649 | 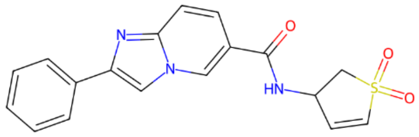 | 353.40 |
| LHX-11 | CL01043593 | 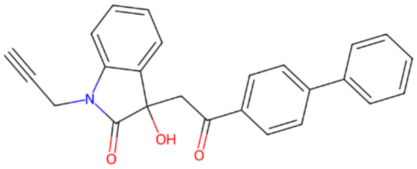 | 381.42 |
